# Surrogate Modelling for the Arabidopsis Flowering Time Gene Regulatory Network

**DOI:** 10.64898/2026.12.26.776833

**Authors:** Felipe Leal Valentim, Aimone Porri

## Abstract

One decade ago, we witnessed a revolution in plant biology pivoted by scientific advancements in ‘omics’ technologies. Back then, dynamic models using complex mathematical equations were proposed for the gene regulation network of flowering time genes. After the pandemics, machine learning (ML) has expanded from a niche academic discipline into a foundational technology. In this work, we piloted a surrogate modelling framework with ML to snapshot the state of the gene regulatory network of flowering time genes. For this, models for the gene expression of SHORT VEGETATIVE PHASE (SVP), FLOWERING LOCUS C (FLC), AGAMOUS-LIKE 24 (AGL24), SUPPRESSOR OF OVEREXPRESSION OF CONSTANS 1 (SOC1), FLOWERING LOCUS T (FT), LEAFY (LFY), FD were implemented in the function of APETALA 1 (AP1); while setting AP1 as output of a target model. We used ARIMA modelling to forecast for 5 time points after the last observation and to assess and to evaluate stationarity of the data. Results show that except for AP1 (Dickey-Fuller=- 6.084, p.pvalue=0.01) there is no evidence that the series is stationary around a trend. Moreover, R squared (R^2^) calculated from the predictions of the surrogate models for each gene (AGL24 R^2^=0.83, SOC1 R^2^=0.78, LFY R^2^=0.87, SVP R^2^=0.93, FLC R^2^=0.88, FT R^2^=0,28, FD R^2^=0,89) suggests that noise reduction can be applied to FT expression. Curves representing declines of AP1 expression were simulated to represent its down-regulation, from which we obtained snapshots of the state of the genes in the network. Altogether, we proved a concept for surrogate modelling of the flowering time genes.

## Introduction

Developmental processes are controlled by tightly coordinated networks of regulators, known as gene regulatory networks (GRNs) that activate and repress gene expression within a spatial and temporal context. In Arabidopsis thaliana, the key components of GRNs, e.g. those controlling major processes in plant reproduction such as the flowering time were first identified in loss of function mutants that affect these processes. The interactions between these regulators later began to be revealed through genetic analyses, resulting in the first, mostly linear, GRN snapshots. In this paper, we piloted a surrogate modelling framework to simulate the state of the GRN of flowering time genes.

In [1], we modelled with ordinary differential equations (ODEs) the regulatory network constituted by a set of core genes controlling Arabidopsis flowering time in order to quantitatively analyse the relationship between their expression levels and the flowering time response. We considered a core gene regulatory network composed of FLOWERING LOCUS T (FT) and seven transcription factor genes: SHORT VEGETATIVE PHASE (SVP), FLOWERING LOCUS C (FLC), AGAMOUS-LIKE 24 (AGL24), SUPPRESSOR OF OVEREXPRESSION OF CONSTANS 1 (SOC1), APETALA1 (AP1), LEAFY (LFY) and FLOWERING LOCUS D (FD). These genes cooperate to activate the flowering orchestrator APETALA1 (AP1).

This allows proper timing of AP1 expression and fine tuning of flowering time in response to diff**e**rent environmental cues.

An important aspect of understanding gene regulatory networks is how variations in one gene of the network are transmitted to other parts of the network, and ultimately how this results in changes in phenotype. Here we present a framework for surrogate modelling of the flowering time genes in function of AP1 to enable simulations for the state of the regulatory network. The target of a surrogate model is another model [2]. Meaning, a surrogate model is a simpler model to generate d**a**ta to feed a more comprehensive one [3]. Many machine learning methods can be used to implement a surr**o**gate modelling framework, but in this concept paper only random forest was tested (Figure 1).

**Figure 1:**
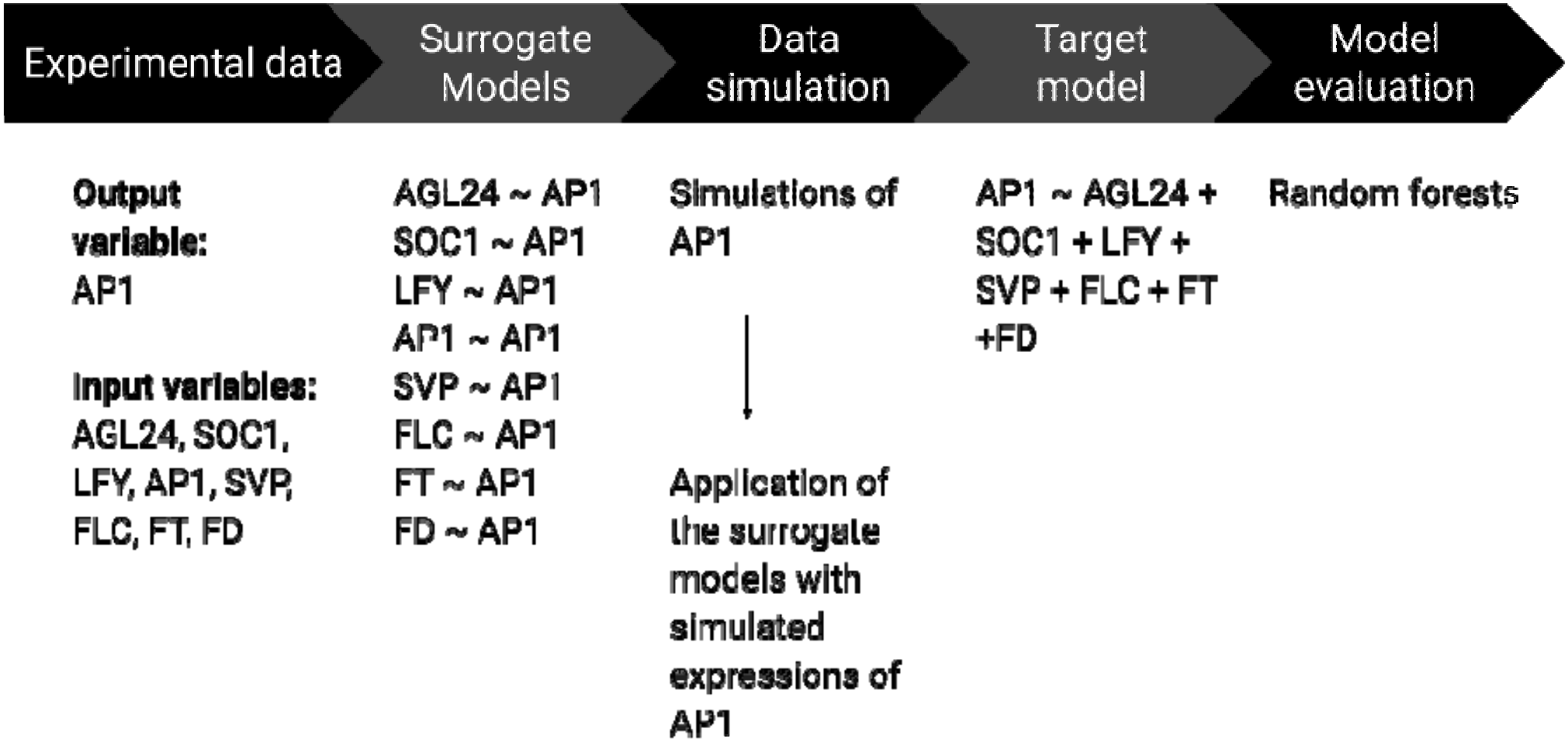
Surrogate modelling framework for the Arabidopsis flowering time GRN.

**Figure 2:**
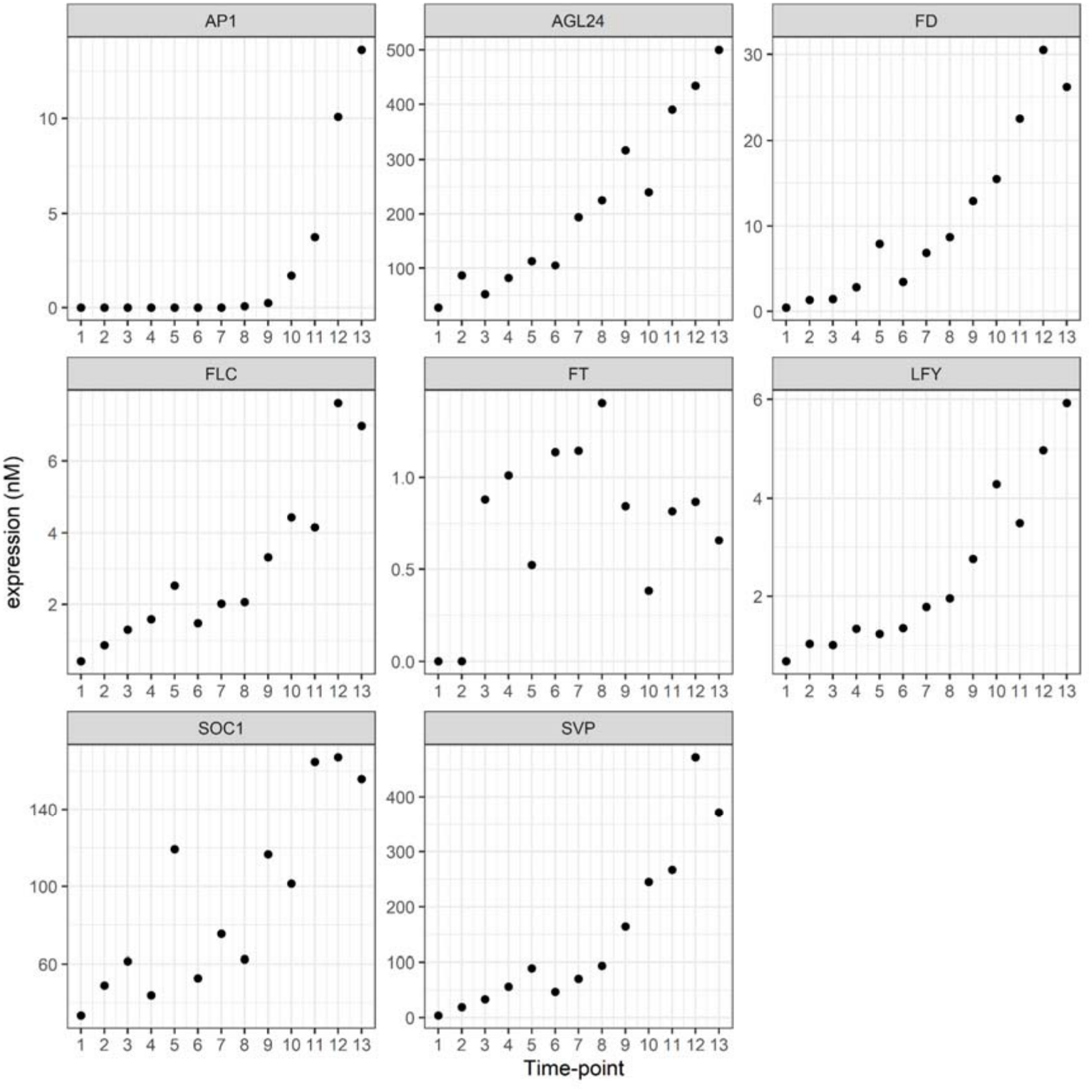
Expression data for the flowering time genes.

We defined the output variable AP1 and all **o**ther genes as input variables. Then, eight surrogate models **w**ere constructed, one for each of the genes (AGL24 ∼ AP1, SOC1 ∼ AP1, LFY ∼ AP1, AP1 ∼ AP1, SVP ∼ AP1, FLC ∼ AP**1**, FT ∼ AP1 and FD ∼ AP1). Simulated data of AP1 were generated to represent its down-regulation, and from these, the state of the network is obtained by predicting the expression of all other genes with the fitted surrogate models. In order for the model to be able to link expre**s**sion changes to changes in flowering time, we propose AP1 in function of all other genes (AP1 ∼AGL24 + SOC1 + LFY + SVP + FLC + FT +FD) as a target model. This is because we can use the moment at which AP1 expression rises above a certain threshold in our model as a proxy for the moment at which flowering starts.

## Results

### Flowering-time expression data

Arima models were automatically obtained from expression data. Moreover, forecasts for 5 time points after the last observation (in blue) were made with forecast::Arima() R package (Figure 3). Furthermore, Augmented Dickey-Fuller test was applied in tseries::adf.test() from R to determine whether the**r**e is sufficient evidence to reject the null hypothesis of a unit root (non-stationary series) in favor of the alternative hypothesis of stationarity. Results show that except for AP1 (Dickey-Fuller=-6.084, p.pvalue=0.01) there is no evi**d**ence that the series is stationary (or stationary around a tr**e**nd). ARIMA model fitting assessment and the Augmented Dickey-Fuller test are shown in Table 1.

**Table 1.** Assessment of the ARIMA model fitting and the Augmented Dickey-Fuller stationarity test .

|  | **ARIMA** |  |  |  |  |  | **Augmented Dickey-Fuller** |  |
| **gene** | **model** | **sigma<sup>2</sup>** | **likelihood** | **AIC** | **AICc** | **BIC** | **Dickey-Fuller** | **p.pvalue** |
|---|---|---|---|---|---|---|---|---|
| AP1 | 0,2,0 | 2.54 | -20.74 | 43.48 | 43.92 | 43.87 | -6.08 | 0.01 |
| AGL24 | 1,1,0 with drift | 2774 | -63.66 | 133.32 | 136.32 | 134.77 | -1.09 | 0.91 |
| FD | 0,1,0 with drift | 15.03 | -32.77 | 69.53 | 70.86 | 70.5 | -0.45 | 0.98 |
| FLC | 0,1,0 | 1.48 | -19.39 | 40.79 | 41.19 | 41.27 | 0.08 | 0.99 |
| FT | 0,0,1 with non-zero | 0.15 | -5.01 | 16.03 | 18.69 | 17.72 | -1.54 | 0.75 |
| LFY | 0,1,0 with drift | 0.45 | -11.62 | 27.25 | 28.58 | 28.22 | -0.44 | 0.98 |
| SOC1 | 1,1,0 | 1168 | -59.05 | 122.09 | 123.42 | 123.06 | -1.43 | 0.79 |
| SVP | 0,1,0 | 5764 | -68.98 | 139.97 | 140.37 | 140.45 | -0.34 | 0.98 |

**Figure 3:**
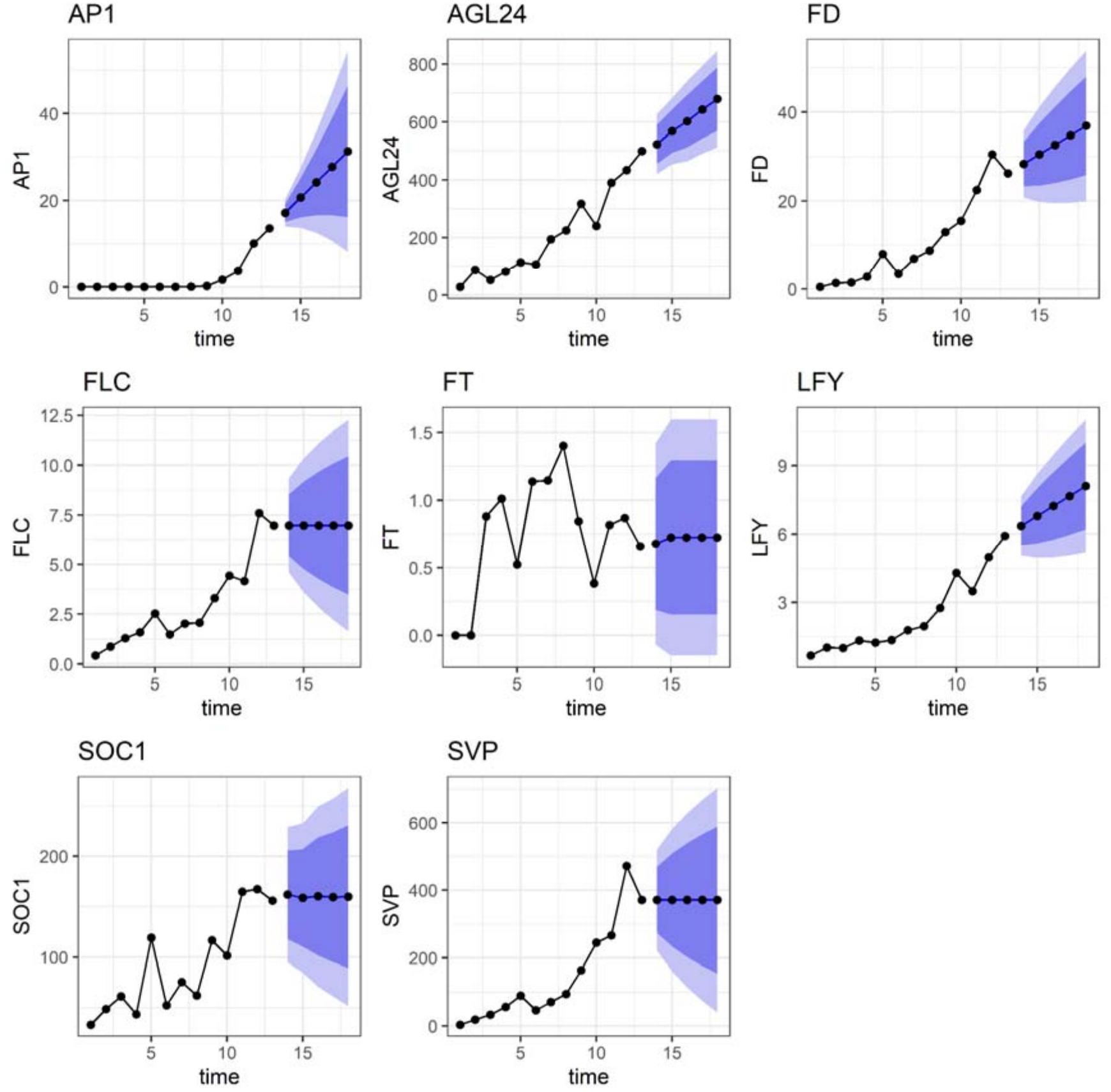
Expression data for the flowering time genes. Stationarity tests were performed with Augmented Dickey-Fuller (ADF).

Furthermore, Correlation plots for the AP1 against each other genes (AGL24, FD, FLC, FT, LFY, SOC1, SVP) were investigated (see Figure 3).

Results showed that only FT is not significantly correlated with AP1 (Pearson’s -0.0078, p=0.98). Because of this, time-series trend analysis was applied to this gene with linear and loess regression (see Figure 5). Results show that FT expression is indeed not stationary as can be suspected from data.

**Figure 4:**
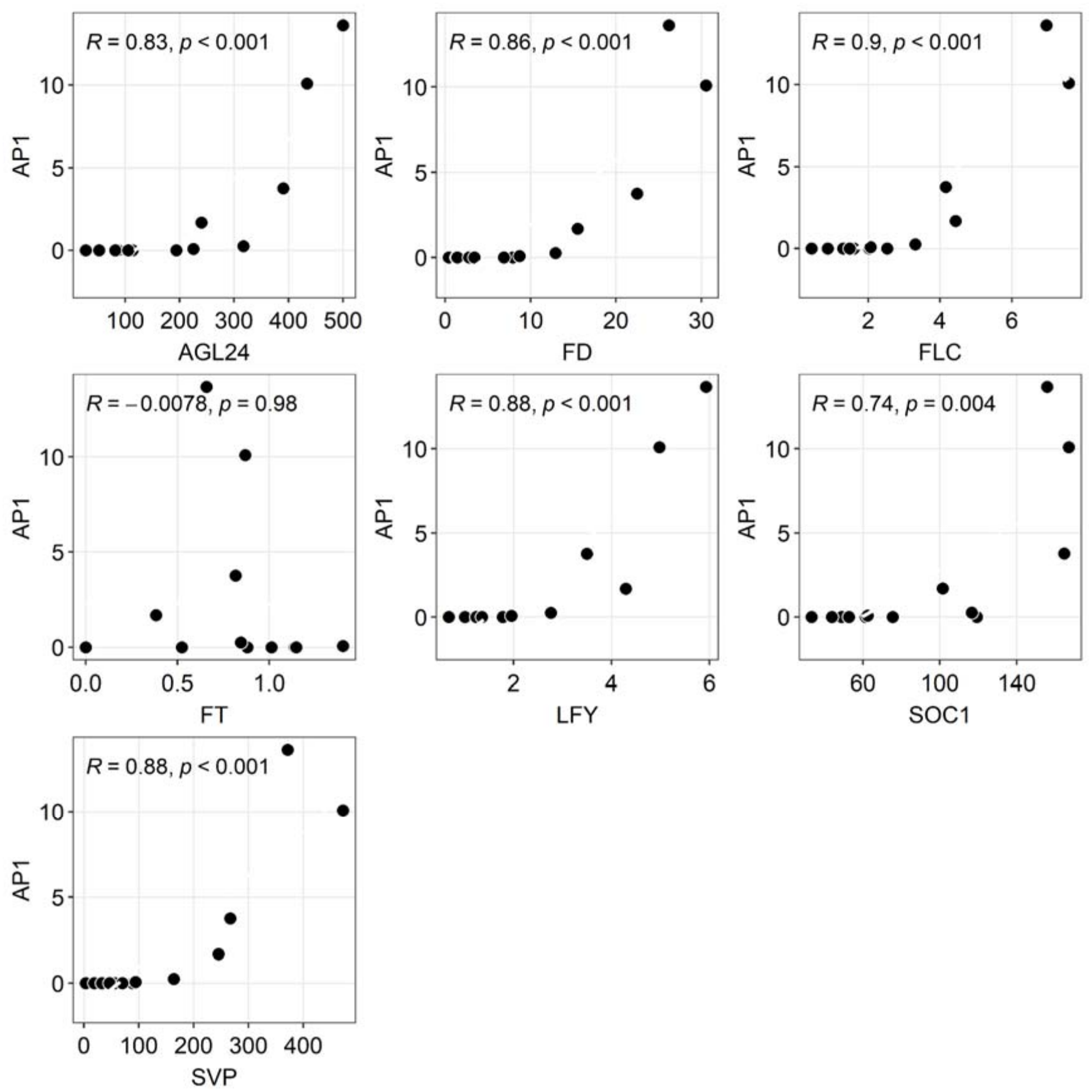
Correlation plots for the expression AP1 against each other genes (AGL24, FD, FLC, FT, LFY, SOC1, SVP).

**Figure 5:**
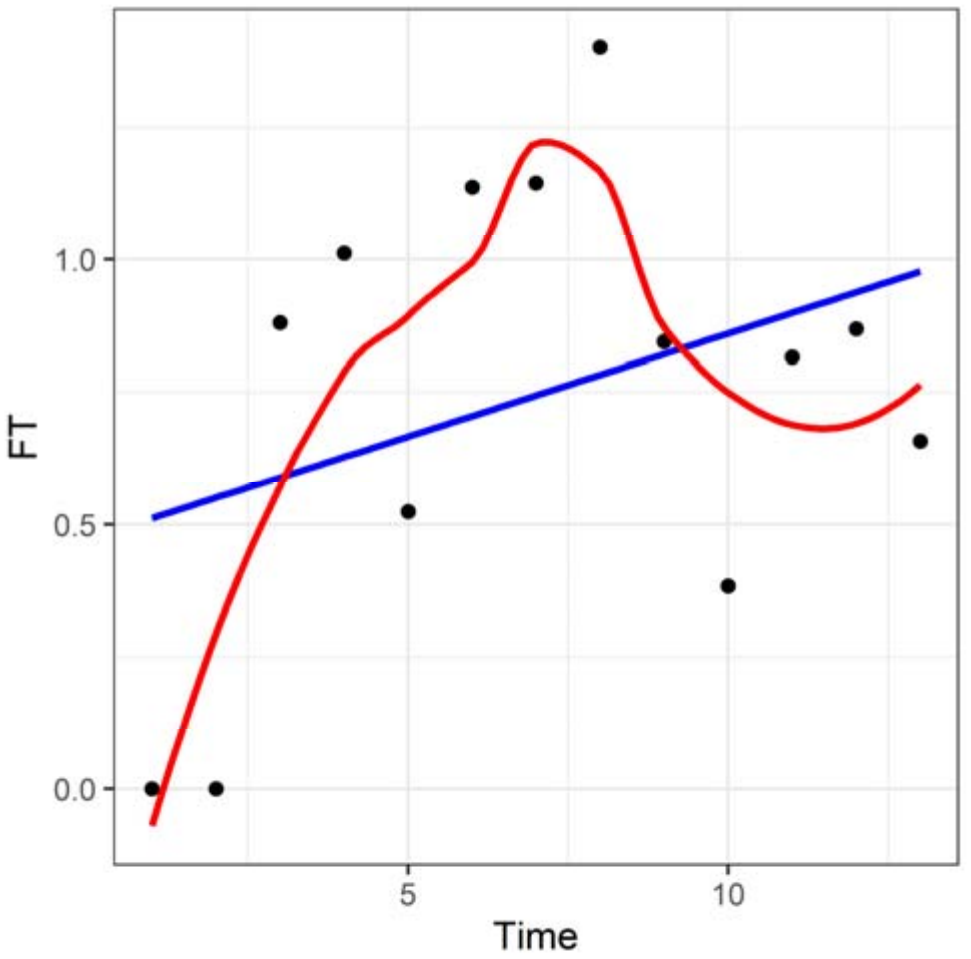
Trend analyses for the expression of FT with linear (in blue) and loess regression (in red).

### Surrogate models

Surrogate models for the expression of each flowering time gene in function of AP1 were designed, and random forest was used to fit the data. Figure 6 shows the expression data and random forest predictions. Table 2 shows the assessment of the model predictions.

**Table 2.** Assessment of the Random Forest model predictions. The value of the fitted parameter mtry, the Root Mean Squared Error (RMSE), the R squared (R^2^), the Mean Absolute Error (MAE); and their respective standard deviation (RMSE SD, R^2^ SD, MAE SD) are shown in the table.

| **gene** | **mtry** | **RMSE** | **R<sup>2</sup>** | **MAE** | **RMSE SD** | **R<sup>2</sup> SD** | **MAE SD** |
|---|---|---|---|---|---|---|---|
| AGL24 | 2 | 85,943 | 0,83 | 72,821 | 25,682 | 0,156 | 23,631 |
| SOC1 | 2 | 32,568 | 0,782 | 27,052 | 13,031 | 0,208 | 11,357 |
| LFY | 2 | 0,997 | 0,868 | 0,814 | 0,423 | 0,102 | 0,358 |
| SVP | 2 | 65,788 | 0,928 | 53,561 | 26,902 | 0,06 | 20,831 |
| FLC | 2 | 1,216 | 0,88 | 1,041 | 0,783 | 0,178 | 0,694 |
| FT | 2 | 0,484 | 0,284 | 0,415 | 0,127 | 0,339 | 0,118 |
| FD | 2 | 5,689 | 0,883 | 4,939 | 2,314 | 0,086 | 1,927 |

**Figure 6:**
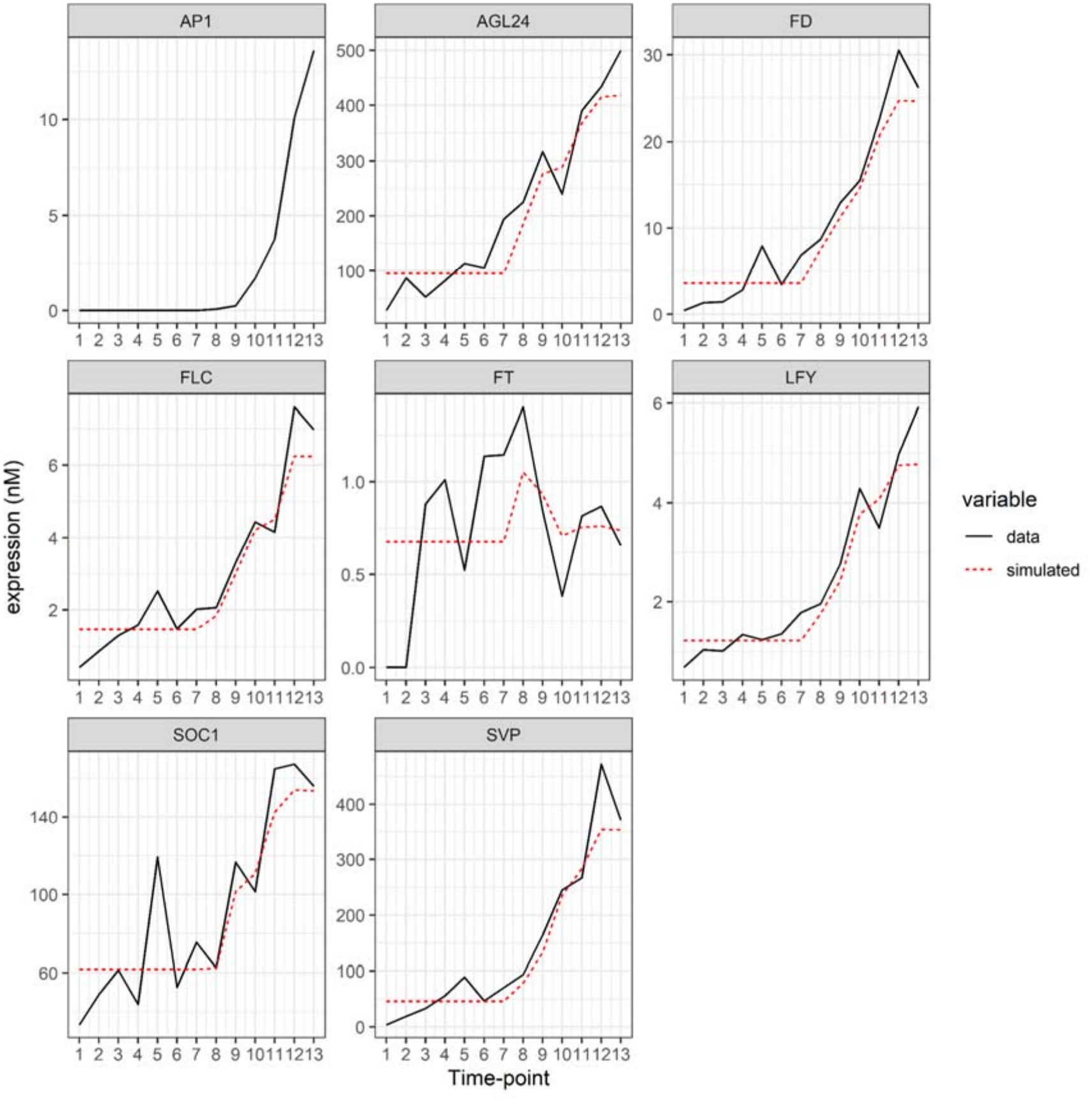
Trend analyses for the expression of FT with linear (in blue) and loess regression (in red).

**Figure 7:**
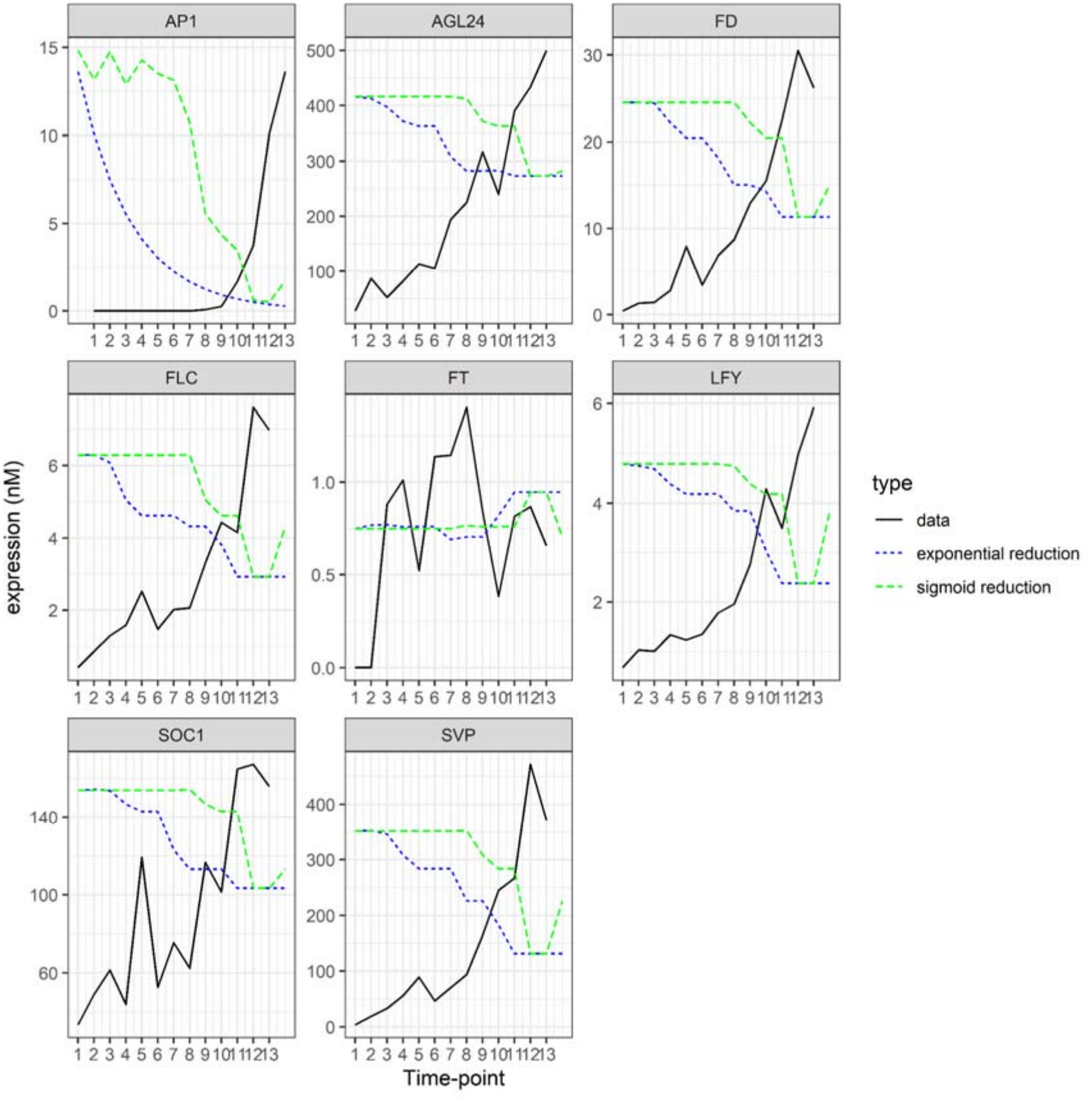
Expression data versus simulations from the down-regulated curves of simulated AP1 with exponential reduction (dashed blue) or sigmoid reduction curves (dashed green).

The surrogate models need replicates to be assessed in depth. From a bioinformatics and biostatistics perspective, the challenge is to implement more machine learning methods. This could lead to: 1) infer the modes of action of the genes (activator or repressor) in relation to AP1.

Results show that noise reduction can be applied to FT expression before fitting the surrogate models.

### Simulations

Curves representing declines of AP1 expression were simulated to represent its down-regulation, then the expression of all other flowering time genes were predicted from the surrogate models. Figure 4 shows the snapshot of the GRN when AP1 is in simulated decline. In spite **o**f the fact there are no replicates, the results induce us to w**a**nt to see a repressive relationship between FT and AP1. FT is produced in the leaves and moves to the shoot **a**pical meristem. FT has the potential to interact with FD [1] and a complex formation is supposed to occur.

## Discussion

We note there is no replicate in the data. However, we can fit the ARIMA models automatically. In addition, stationarity tests were applied. The time-course of FT expression specifically was investigated for its trend and stationarity test results. Results suggest that noise reduction can be applied to the time-course of this gene. We only used Random Forest but the framework can be extended for many other machine learning methods. We aim**e**d to obtain a picture of the Arabidopsis thaliana flowering time integration network, by investigating a core gene regul**a**tory set of eight genes : SHORT VEGETATIVE PHASE (SVP), FLOWERING LOCUS C (FLC), AGAMOUS-LIKE 24 (AGL24), SUPPRESSOR OF OVEREXPRESSION OF CONSTANS 1 (SOC1), APETALA1 (AP1), FLOWERING LOCUS T (FT), LEAFY (LFY) and FD. Concluding, our surrogate model for flowering time gene regulation enables us to picture the state of the genes in the network given simulations of the flowering orchestrator AP1. We proved a concept for surrogate modelling of the flowering time genes.

## Conclusion

Altogether, we proved a concept for surrogate modelling of the flowering time genes.

## Author contributions

Felipe Leal Valentim (FLV) and Aimone Porri (AP) conceived the concept. FLV implemented the scripts and wrote the paper.

## Materials and Methods

Expression data was downloaded from [1]. It must be noted that no replicates of the experimental data were considered, instead only the mean of the gene expression (Figure 2) was used. We made available the R scripts on GitHub [5]. We also note that only Random Forest was tested in this pilot, but the framework and the code are easily extensible to implement various other machine learning methods.

